# Futile courtship experience recalibrates female mating decisions in *Drosophila*

**DOI:** 10.64898/2026.12.21.775719

**Authors:** Jie Chen, Peiwen Zhu, Lei Yang, Qingling Peng, Shun-Fan Wu, Yufeng Pan

**Affiliations:** State Key Laboratory of Agricultural and Forestry Biosecurity, College of Plant Protection, Nanjing Agricultural University, Nanjing 211800, China; The Key Laboratory of Developmental Genes and Human Disease, Jiangsu Key Laboratory of Brain Science and Medicine, School of Life Science and Technology, Southeast University, Nanjing 210096, China; Co-innovation Center of Neuroregeneration, Nantong University, Nantong 226019, China

**Keywords:** Courtship experience, female receptivity, mating decision, mechanosensation, sexual selection

## Abstract

In many species, females experience repeated courtship without mating, but whether and how such encounters influence subsequent mating decisions remain poorly understood. Here, we used *Drosophila* males that court females but cannot copulate to isolate the effects of courtship experience from those of mating. We found that repeated futile courtship progressively reduces female receptivity, and this effect largely reverses after females are separated from males. This experience depends on physical contact with courting males, particularly wing contact, rather than male-derived pheromonal or visual cues. Mechanosensory neurons expressing the transmembrane channel-like (TMC) protein are required for this experience-dependent behavioral change. Sustained activation of TMC neurons or downstream GABAergic earmuff neurons is sufficient to mimic the behavioral effect of futile courtship experience. Furthermore, GABAergic signaling from earmuff neurons is required for this experience-dependent reduction in female receptivity, and activation of earmuff neurons functionally suppresses pC1 neurons, a central node controlling female receptivity. Experienced females exhibit reduced pC1 responsiveness to weak activation while retaining responses to stronger activation, consistent with an elevated activation threshold. Interestingly, despite their reduced overall receptivity, experienced females show a stronger bias toward mature males among those that mate in a binary-choice assay and exhibit increased reproductive output after mating. Together, these findings establish courtship without mating as a biologically consequential form of social experience and identify a neural pathway through which repeated mechanosensory input modifies subsequent female mating decisions. Our study provides insights into how prior social interactions dynamically shape reproductive behavior and potentially influence sexual selection.

## Introduction

In species where males court and females choose, many courtship encounters do not culminate in mating. In Victoria’s riflebird, less than 10% of recorded male courtship ended in copulation, and in the majority of cases the female left the display perch before the male reached the maximal display rate [1, 2]. Similarly, in *Aedes aegypti*, only ∼15% of male mating attempts toward virgin females lead to copulation [3]. These observations suggest that unconsummated courtship can constitute a substantial component of female social experience. Its consequences, however, remain poorly understood. A major experimental challenge is that courtship and mating are usually correlated, as females that receive the most courtship are also the most likely to mate, while mating itself profoundly changes female physiology and behavior [4-11]. Separating the effects of courtship from those of copulation is therefore necessary to determine whether unsuccessful courtship encounters influence subsequent female behavior.

Even in the model animal *Drosophila*, experience-dependent changes in female receptivity have been studied mainly in the context of mating. Copulation with seminal fluid transfer reduces subsequent receptivity and increases egg laying [4, 5], and the sensory experience of copulation alone, without seminal fluid transfer, is sufficient to reduce receptivity [12]. Mated females also become choosier than virgins when selecting a subsequent partner [13]. Females can also acquire mate preferences without mating themselves, by observing other females. Virgin females that watch other females accept a male of one color and reject a male of another color later mate more often with males of the accepted color [14, 15]. In each of these cases, however, the relevant experience involves copulation, either directly or through observation. Whether courtship experience alone, without culminating in mating, can alter subsequent mating decisions is unclear.

Extensive work has established pC1 neurons as a central node in the neural circuitry controlling female mating decisions [16-19], providing a framework for asking how prior experience might alter subsequent acceptance. These central pC1 neurons are sexually dimorphic [20-23] and integrate courtship-related sensory input, including the male pheromone 11-*cis*-vaccenyl acetate and courtship song [16, 17], to promote sexual receptivity. They also integrate internal states related to sexual maturity, nutrition and mating status [24-26]. Beyond sexual receptivity, female pC1 neurons also regulate a range of other innate behaviors [18, 27-31]. However, whether repeated courtship without mating alters this circuit, and which sensory signals convey such experience, remain unclear.

Here we separate courtship from mating using *fruitless* (*fru*) knockdown and mutant males, which court females but cannot copulate [32, 33]. This paradigm allows us to examine the consequences of repeated courtship in the absence of mating. We find that this futile courtship experience progressively and reversibly reduces female receptivity and requires wing mechanosensory input through TMC neurons. GABAergic earmuff neurons are required downstream of this sensory input and functionally suppress pC1 neurons. Although experienced females are less receptive overall, they show a stronger bias toward mature males in a binary-choice assay and produce more offspring after mating. Together, these findings suggest that futile courtship experience recalibrates female mating decisions rather than simply suppressing mating.

## Results

### Futile courtship experience reduces female receptivity

To isolate the effects of repeated courtship from those of mating, we generated an ‘experienced’ group by housing 10 wild-type *Canton-S* (*CS*) females with 10 *fruitless* (*fru*) RNAi or *fru* mutant males, which court females but cannot copulate [32, 33], for 7 days. A ‘naïve’ control group consisted of 20 single-sex-housed *CS* females (Fig. 1A). *fru* mutant males were first group-housed for 5-7 days beforehand to acquire experience-dependent courtship ability [32]. We found that experienced females copulated with *CS* males at significantly lower rates than naïve females, although females in both groups were virgins (Fig. 1B and 1C). The same reduction was observed after 14 days of housing experience (Fig. 1D). The reduction in receptivity was not explained by female housing density or differences in male courtship (Fig. S1A-C). These results indicate that courtship without copulation reduces subsequent female receptivity.

**Fig. 1.**
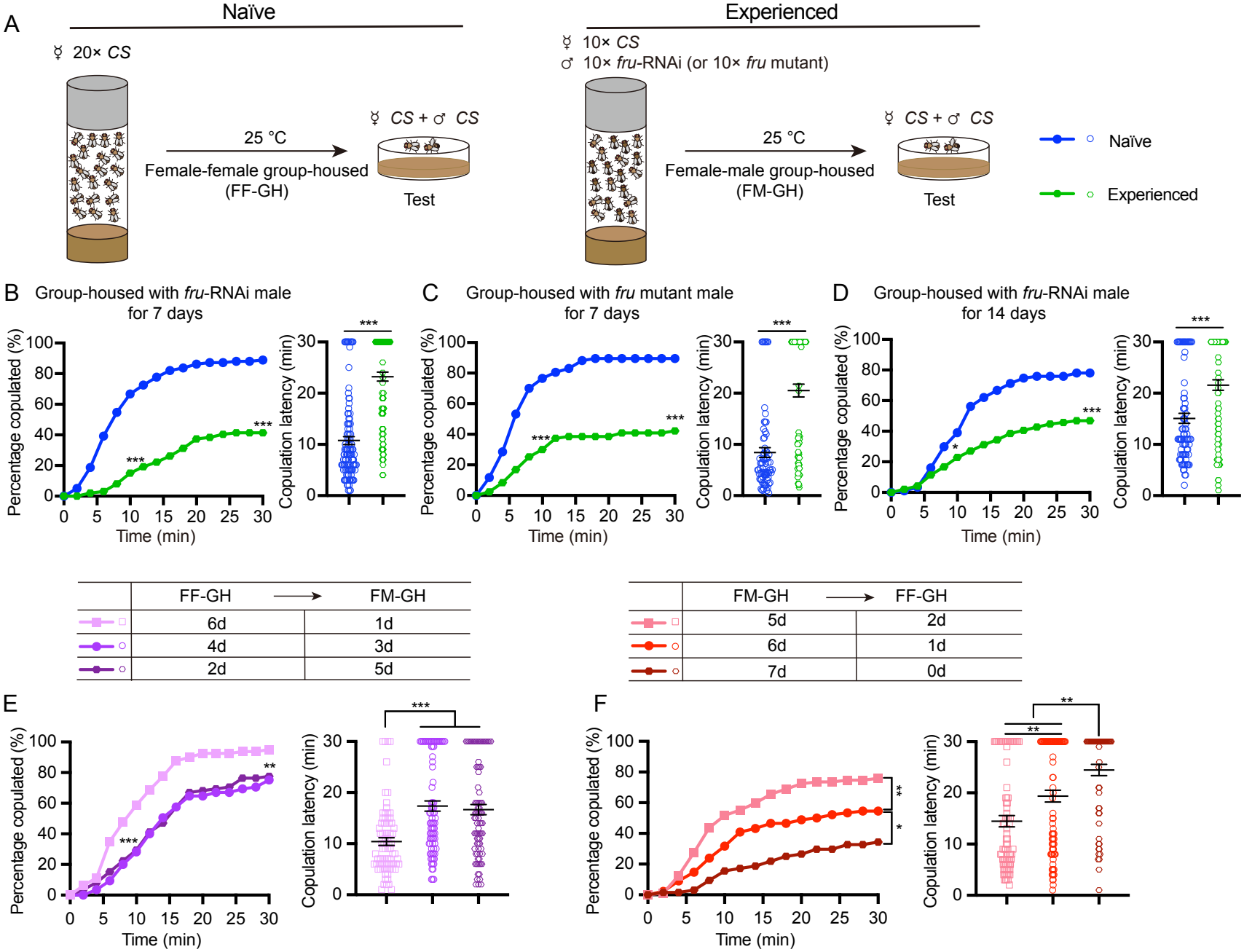
Futile courtship experience progressively and reversibly reduces female receptivity. (*A*) Schematic of the naïve and experienced housing conditions. Naïve females were 20 group-housed *CS* virgins (FF-GH). Experienced females were 10 *CS* virgins co-housed with 10 *fru*-RNAi or *fru* mutant males (FM-GH). *fru* mutant males were group-housed for 5-7 d before co-housing to acquire experience-dependent courtship ability. Females were then tested individually with a fresh 4-6-d-old *CS* male. (*B-D*) Cumulative copulation percentage (left) and copulation latency (right) for naïve vs. experienced females after 7 d with *fru*-RNAi males (*B*) or 14 d (*D*), or with *fru* mutant males for 7 d (*C*). n = 117 and 99 (*B*), n = 77 and 83 (*C*), n = 87 and 96 (*D*) for naïve or experienced females, respectively. (*E*) Time-dependent suppression of female receptivity induced by mixed-housing with *fru*-RNAi males (n = 79, 85, 85 for 1-, 3-, 5-d groups). (*F*) Gradual recovery of receptivity following separation from *fru*-RNAi males (n = 87, 88, 64 for 2-, 1-, 0-d post-separation groups). Copulation percentages at 10-min and 30-min time points were compared using chi-square tests. Copulation latency was analyzed using unpaired *t* tests (*B-D*) or one-way ANOVA followed by Tukey’s post hoc test (*E* and *F*). *p < 0.05, **p < 0.01, ***p < 0.001. Error bars represent SEM.

We next asked how this effect develops over time and whether it persists after exposure ends. Females were first single-sex-housed for 2, 4, or 6 days and then housed with *fru*-RNAi males for 5, 3, or 1 days, respectively, so that all were 7 days old at testing. We found that one day of exposure had no effect, with over 80% of females copulating within 30 min, whereas 3 or 5 days produced significant reductions (Fig. 1E). Conversely, females housed with males for 5 or 6 days and then returned to single-sex housing recovered. One day of separation produced a significant increase in receptivity, and after two days more than 75% of females copulated within 30 min, significantly higher than both the continuously housed group and the one-day separation group (Fig. 1F). Thus, the reduction in female receptivity develops over several days of courtship exposure and reverses after exposure ends.

### Wing contact conveys futile courtship experience through mechanosensory TMC neurons

We next tested which sensory cues were required during the 7-day housing period. First, we used the pan-neuronal *elav-GAL4* driver to knock down *transformer* (*tra*), generating masculinized females that court other females [34-36]. Because *tra* was knocked down only in neurons, these females retain a female-typical cuticular hydrocarbon profile while displaying male-type courtship. After 7 days of housing with masculinized females, *CS* females were still less receptive than naïve controls (Fig. 2A and S2A), indicating that courtship in the absence of male-derived pheromonal cues was sufficient to induce the reduction in receptivity. Second, we housed flies in constant darkness and tested them under normal light. These experienced females again showed reduced receptivity (Fig. 2B and S2B), indicating that vision during housing is not required. Third, we separated females from *fru*-RNAi males with a transparent perforated barrier that permitted olfactory, auditory, and visual cues but prevented physical contact. These females were as receptive as naïve controls (Fig. 2C and Fig. S2C). Physical contact with males is therefore necessary for the experience-dependent reduction in female receptivity, whereas male-derived pheromonal and visual cues are dispensable.

**Fig. 2.**
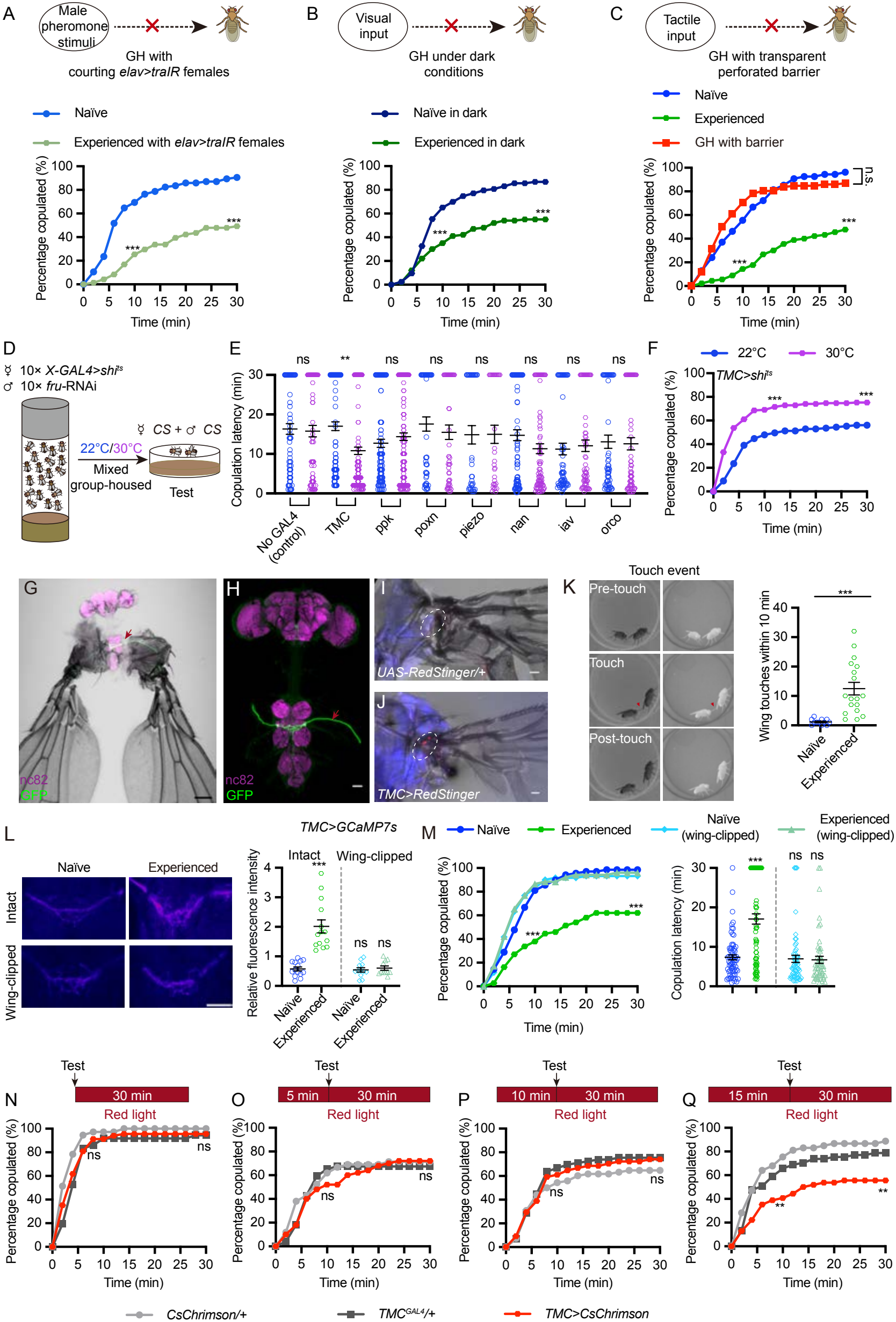
Wing mechanosensation underlies experience-dependent changes in female receptivity. (*A*) Cumulative copulation percentage of females group-housed with masculinized females for 7 days. n = 85 and 71 for naïve and experienced females, respectively. (*B*) Cumulative copulation percentage of females mixed-housed with *fru-*RNAi males in constant darkness for 7 days. n = 83 and 100 for naïve in dark and experienced in dark, respectively. (*C*) Cumulative copulation percentage of naïve females, experienced females, and females housed with *fru*-RNAi males but separated from them by a transparent perforated barrier, which permitted olfactory, auditory and visual communication while preventing physical contact. n = 54, 92, and 90, respectively. (*D*) Schematic diagram of experimental conditions for females expressing *shi^ts^* to temporarily silence specific sensory neurons when mixed-housed with *fru*-RNAi males. (*E*) Copulation latency of females in which specific sensory neurons were temporarily silenced when mixed-housed with *fru-RNAi* males. n = 76, 74, 123, 162, 116, 153, 53, 48, 36, 32, 86, 84, 64, 65, 56, 66 from left to right. (*F*) Cumulative copulation percentage of *TMC*-driving *shi^ts^* females mixed-housed with *fru*-RNAi males for 7 days and maintained at 22 °C or 30 °C. n = 123 and 162. (*G* and *H*) Projection patterns of TMC neurons in the CNS and wing hinge visualized using *UAS-myrGFP* expression driven by *TMC^GAL4^*. Projection neurons in VNC are indicated with red arrows. Scale bars: 200 μm in (*G*) and 50 μm in (*H*). (*I* and *J*) Somata of TMC neurons located in the wing hinge. Genotypes: *UAS-RedStinger/+* (*I*, control); *TMC^GAL4^>UAS-RedStinger* (*J*). White dashed circles mark the positions of somata. Scale bar, 50 μm. (*K*) Number of wing touches received by a focal female within 10 min. n = 12 and 18 for naïve or experienced females, respectively. Representative images show a male touching a female’s wing before, during, and after a touch event; the red arrow indicates the position of the male foreleg on the female wing. (*L*) Quantification of basal GCaMP7s signals in TMC neuron arborizations in dorsal T2 of intact and wing-clipped females under naïve or experienced conditions. n = 14, 14, 12, and 11, respectively. Scale bar, 50 μm. (*M*) Cumulative copulation percentage (left) and copulation latency (right) of naïve females, experienced females, wing-clipped naïve females and wing-clipped experienced females. n = 69, 75, 52, and 60 respectively. (*N-Q*) Cumulative copulation percentage following photoactivation of TMC neurons at defined behavioral phases. n = 36, 37, and 68 (*N*). n = 42, 49, and 50 (*O*). n = 68, 69, and 54 (*P*). n = 54, 61, and 54 (*Q*). Chi-square tests were used to compare cumulative copulation percentages at the 10-min and 30-min time points within each group (*A-C*, *F*, *M*, *N-Q*). One-way ANOVA with Tukey’s post-hoc test for multiple comparisons was performed in (*E* and *L*). Mann-Whitney U test was performed in (*K*). ns, not significant; *p < 0.05, **p < 0.01, and ***p < 0.001. Error bars represent SEM.

To identify the sensory neurons involved, we used the temperature-sensitive *shibire^ts^* (*shi^ts^*) [37] to silence candidate neurons specifically during the housing period. Females expressing *shi^ts^* under candidate sensory drivers were housed with *fru*-RNAi males at 30 °C (restrictive) or 22 °C (permissive) for 7 days (Fig. 2D). Of these, only silencing mechanosensory transmembrane channel-like (TMC) neurons driven by *TMC^GAL4^* [38] restored receptivity, shortening copulation latency (Fig. 2E) and increasing copulation rate (Fig. 2F and S2D-K). TMC neurons are therefore required during the housing period for the experience-dependent reduction in female receptivity.

We next examined the anatomy of TMC neurons. *TMC^GAL4^*-driven myrGFP was observed predominantly in the ventral nerve cord, with weaker arborization extending to the brain (Fig. 2G, 2H and S3A). Within the ventral nerve cord, the densest arborization lay dorsally in the mesothoracic neuromere (T2), where wing sensory afferents enter [39, 40]. *TMC^GAL4^*-driven RedStinger also labeled TMC somata at the wing hinge (Fig. 2 I and 2J), a region containing mechanosensory neurons that detect wing deformation [41]. Thus, TMC neurons labeled by the *TMC^GAL4^* are positioned to receive mechanosensory input from the wing.

To ask whether females receive wing contact from group housing, we took flies directly from their food vials on the final day of housing and assayed single-pair courtship. We found that females received frequent foreleg-to-wing contacts from *fru-*RNAi males, but not from other females (Fig. 2K). These results suggest that females received substantially more wing contact under the experienced housing condition.

We next asked whether TMC neuronal activity differed with housing experience. Using *TMC^GAL4^* to drive *UAS-GCaMP7s* and imaging their arborizations in dorsal T2, we found that basal calcium was significantly higher in experienced than in naïve females (Fig. 2L). Removing both wings before housing abolished this difference (Fig. 2L). The elevation of basal TMC activity that accompanies mixed-sex housing therefore depends on the presence of the female wing.

We next tested whether the wings were required for the behavioral effect. We found that wing-clipped experienced females were as receptive as naïve controls, and both were significantly more receptive than intact experienced females (Fig. 2M). Thus, wing-dependent sensory input is required for the experience-dependent reduction in female receptivity.

Finally, we asked whether TMC activation was sufficient to reduce receptivity. Photoactivating TMC neurons with *UAS-CsChrimson* only during the receptivity assay had no effect (Fig. 2N and S2L). Preactivation for 5 or 10 min was also ineffective, whereas 15 min of preactivation followed by continued activation during the assay significantly reduced receptivity (Fig. 2O-2Q and S2M-S2O). Thus, TMC activation reduces female receptivity when initiated before and maintained during the receptivity assay, but not when confined to the assay period.

### GABAergic earmuff neurons act downstream of TMC neurons to reduce female receptivity

To identify the relevant downstream neurons, we focused on cells positive for *doublesex* (*dsx*) or *fru*, two sex-determination genes that control many aspects of sexual development and behavior in *Drosophila* [22, 42], and used an optimized *trans*-synaptic tracing tool, *trans*-Tango [43, 44], to label postsynaptic partners of TMC neurons (Fig. 3A). We did not detect consistently labeled *dsx*-positive neurons (Fig. S3B and S3C) but identified a stable population of *fru*-positive downstream neurons (Fig. 3B). Comparing their morphology with FlyWire (https://flywire.ai), a proofread whole-brain connectome [45, 46], we assigned them to the GABAergic earmuff neurons (Fig. 3C, top). An earmuff split-GAL4 driver was obtained and confirmed to label these neurons (Fig. 3C, bottom, and Fig. S3D).

**Fig. 3.**
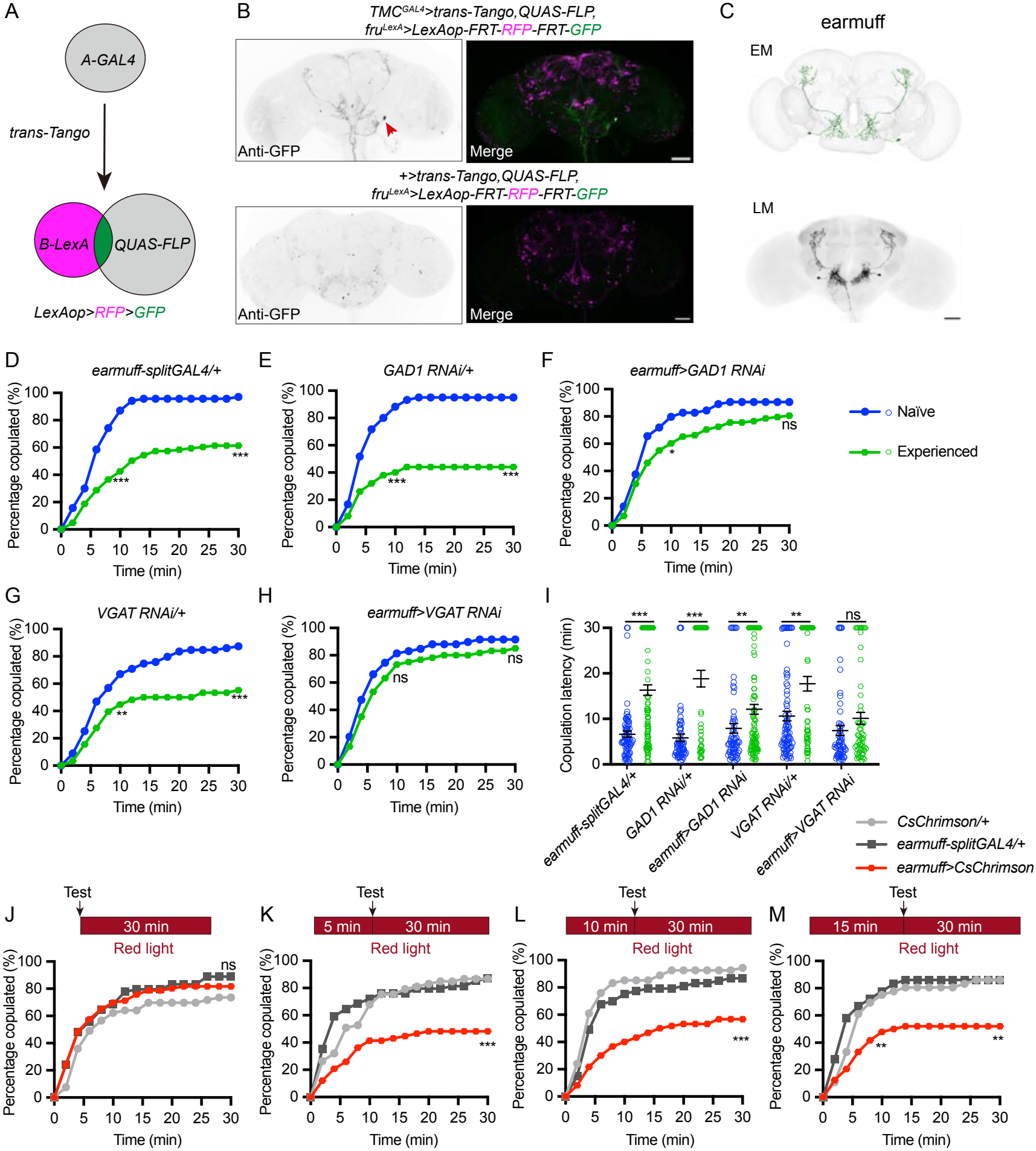
GABAergic earmuff neurons mediate experience-dependent changes in female receptivity. (*A*) Schematic diagram of the restricted trans-Tango method to probe synaptic connections between *GAL4*-expressing upstream neurons and *LexA*-labeled target neurons. (*B*) Direct synaptic contacts between TMC and *fru* neurons were identified using the restricted trans-Tango system. Brains were stained with anti-GFP (green) and anti-RFP (magenta). Anti-GFP-labeled neurons are downstream of TMC neurons. Anti-RFP-labeled neurons are non-downstream neurons. Red arrow indicates the cell body. Scale bars, 50 μm. (*C*) Electron microscopy (EM) reconstructions (top) and confocal light microscopy (LM) images (bottom) of earmuff neurons. (*D-H*) Cumulative copulation percentage of *earmuff > GAD1 RNAi* or *earmuff > VGAT RNAi* and control females in naïve or experienced conditions. n = 70 and 101 (*D*), n = 60 and 50 (*E*), n = 64 and 98 (*F*), n = 79 and 58 (*G*), n = 59 and 60 (*H*) for naïve or experienced females, respectively. (*I*) Copulation latency of naïve or experienced females with indicated genotypes. n = 70, 101, 60, 50, 64, 98, 79, 58, 59, 60 from left to right. (*J-M*) Cumulative copulation percentage following photoactivation of earmuff neurons at defined behavioral phases. n = 62, 54, and 66 (*J*). n = 54, 53, and 60 (*K*). n = 53, 54, and 57 (*L*). n = 54, 54, and 60 (*M*). Chi-square tests were used to compare cumulative copulation percentages at the 10-min and 30-min time points within each group (*D-H* and *J-M*). One-way ANOVA with Tukey’s post-hoc test for multiple comparisons was performed in (*I*). ns, not significant; *p < 0.05, **p < 0.01, and ***p < 0.001. Error bars represent SEM.

Because earmuff neurons are GABAergic, we asked whether their inhibitory output is required for the receptivity decrease. We independently knocked down two genes essential for GABAergic transmission, *glutamic acid decarboxylase 1* (*GAD1*), which encodes the GABA synthetic enzyme, and *vesicular GABA transporter* (*VGAT*), which is required for loading GABA into synaptic vesicles. Knocking down *GAD1* in earmuff neurons partially restored the receptivity of experienced females, which did not differ from controls at 30 min but remained below naïve controls at 10 min (Fig. 3F). Knocking down *VGAT* abolished the difference between experienced and naïve females (Fig. 3H). Both parental controls and the driver control retained the experience-dependent reduction (Fig. 3D-3I). These results indicate that GABAergic output from earmuff neurons is required for futile courtship experience to reduce receptivity.

We then asked whether activation of earmuff neurons was sufficient to reduce receptivity using earmuff split-*GAL4* to drive *UAS-CsChrimson*. Activation confined to the receptivity assay had no effect (Fig. 3J and S3E), whereas 5, 10, or 15 min of preactivation followed by continued activation during the assay reduced receptivity (Fig. 3K-3M and S3F-S3H). As with TMC neurons, activation of earmuff neurons reduces receptivity only when it has been sustained before the female meets a male.

### Futile courtship experience reduces the excitability of pC1 neurons

Female-specific pC1 neurons are regarded as the command center for female receptivity [16, 17, 47]. We therefore investigated whether they mediate the behavioral effects of futile courtship experience. We first examined the expression pattern of the *pC1-SS2* driver and the electron microscopy reconstructions of pC1 neurons (Fig. 4A). The labeling matched the known morphology of pC1 neurons, and *pC1-SS2* has been shown to cover all pC1 subtypes [17, 18]. We found that basal GCaMP7s fluorescence in pC1 projections was lower in experienced than in naïve females (Fig. 4B). Thus, futile courtship experience is associated with reduced basal GCaMP7s fluorescence in pC1 neurons.

**Fig. 4.**
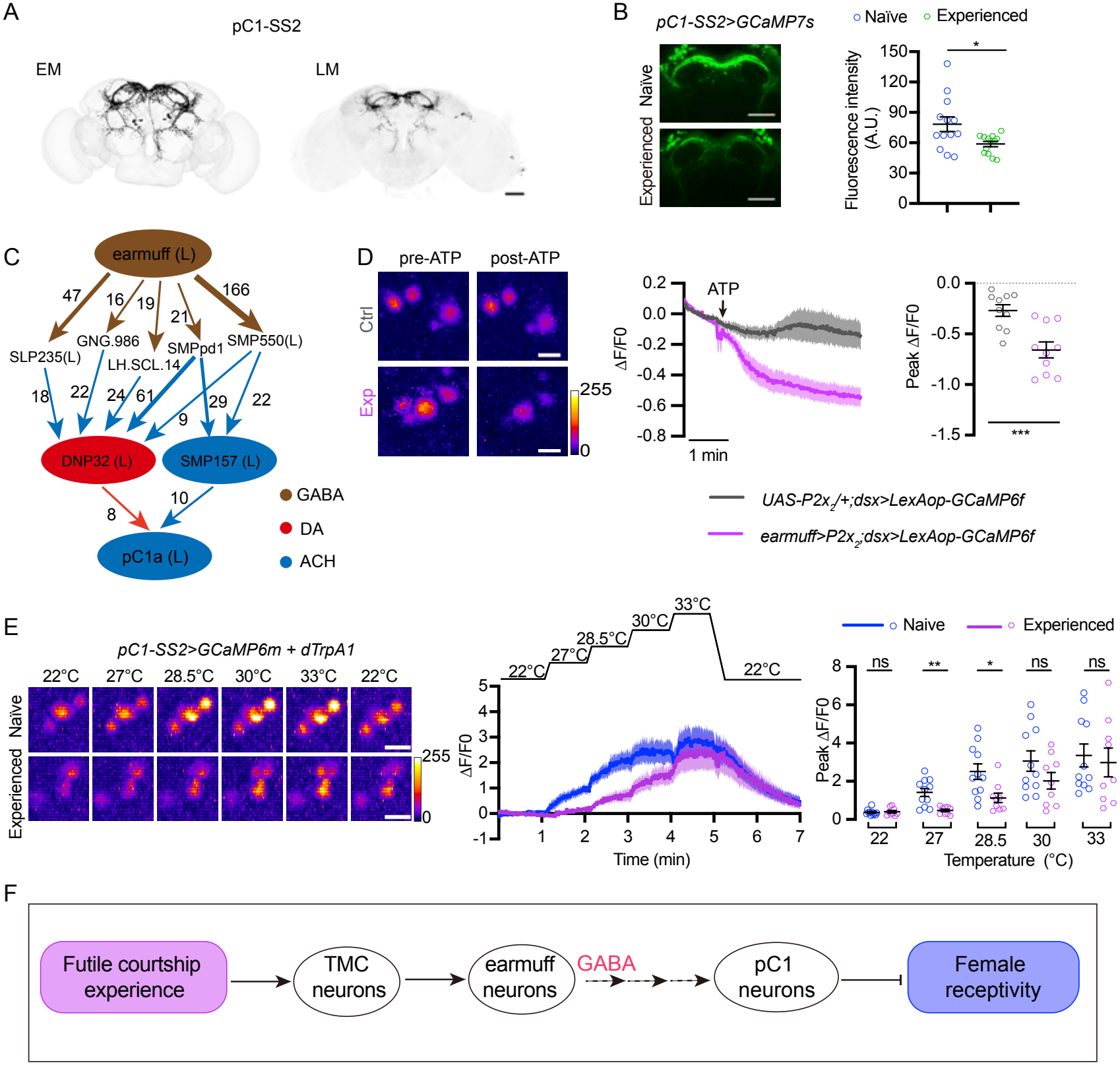
Futile courtship experience alters pC1 neuronal responsiveness. (A) Left: the electron microscopy (EM) data obtained from FlyWire dataset. Right: confocal light microscopy (LM) image of pC1 neurons expressing *myrGFP* labeled by *pC1-SS2*. Scale bar, 50 μm. (B) Quantification of basal GCaMP7s signals in pC1 neurons from naïve or experienced females. Left: representative pseudocolored images. n = 13 for each. Scale bars, 50 μm. (*C*) Putative multisynaptic connectivity between earmuff neurons and pC1a neurons identified using the FlyWire connectome dataset, showing candidate pathways through two layers of interneurons. (*D*) GCaMP6f signals in *dsx*-positive pC1 neuron somata in *earmuff split-GAL4>UAS-P2X_2_; dsx^LexA^>LexAop-GCaMP6f* flies before and after ATP application. n = 10 for each. Scale bar, 10 μm. (*E*) GCaMP6m signals in pC1 neurons of naïve and experienced females during graded thermal activation of dTrpA1. Left: representative pseudocolored images at 22, 27, 28.5, 30 and 33 °C and after return to 22 °C. n = 11 and 9 for naïve and experienced females, respectively. Scale bar, 10 μm. (*F*) A circuit diagram of the pathway from wing mechanosensory TMC neurons to pC1 neurons. Unpaired t-tests were performed in (*B* and *D*). Mann-Whitney U test was performed in (*E*). ns, not significant; *p < 0.05, **p < 0.01, and ***p < 0.001. Error bars represent SEM.

To ask how earmuff neurons might reach pC1, we traced the connectivity between them in FlyWire. Although the reconstructions showed close position between earmuff and pC1 arborizations (Fig. S4A-S4F), earmuff neurons make no direct synaptic contact with pC1 neurons in this dataset. For most pC1 subtypes, the shortest paths ran through two layers of interneurons and were distributed across multiple pathways. These paths were identified for pC1a (Fig. 4C), the subtype implicated in receptivity [48], as well as for the remaining pC1 subtypes (Fig. S4G-S4J). We therefore tested the functional relationship directly by expressing the ATP-gated cation channel P2X_2_ in earmuff neurons while monitoring calcium in *dsx*-positive pC1 somata with GCaMP6f. Bath application of 10 mM ATP suppressed pC1 calcium signals (Fig. 4D). These results indicate that activation of earmuff neurons suppresses pC1 activity through an indirect pathway.

We then tested whether pC1 responsiveness differed after futile courtship experience by co-expressing *UAS-GCaMP6m* and *UAS-dTrpA1* under *pC1-SS2* and delivering graded thermal stimuli at 22 °C (baseline), 27 °C, 28.5 °C, 30 °C, and 33 °C with a fast temperature-control system [49], while monitoring calcium transients in pC1 neurons of both groups. At 27 °C, calcium levels increased relative to baseline in naïve females but not in experienced females (Fig. 4E). At 28.5 °C, calcium levels increased in pC1 neurons of both groups; however, the increase was significantly lower in experienced females than in naïve females (Fig. 4E). At 30 °C and 33 °C, calcium levels increased in pC1 neurons of both experienced and naïve females, and we detected no significant difference between the groups (Fig. 4E). Thus, pC1 neurons in experienced females show reduced responsiveness under the weakest activating condition while retaining responses to stronger activation.

Together, these results support a model in which wing mechanosensory input reaches pC1 through a pathway involving TMC and GABAergic earmuff neurons (Fig. 4F).

### Futile courtship experience strengthens the bias toward mature males and increases reproductive output

If futile courtship experience makes the receptivity circuit less responsive to weak courtship input, it could also alter which males are accepted. Females are expected to be under stronger selection than males to discriminate among partners [50-52], and we therefore asked whether futile courtship experience alters mate choice in females. To test this, we paired each female with one 2-day-old and one 7-day-old male in a binary-choice assay (Fig. 5A). As in single-pair assays, experienced females copulated less often than naïve females (Fig. 5B). Among females that mated, both groups chose the 7-day-old male more often than expected by chance (Fig. 5C), and the preference index was significantly higher in experienced females (Fig. 5D). Thus, among females that mated in the binary-choice assay, futile courtship experience is associated with a stronger bias toward mature males.

**Fig. 5.**
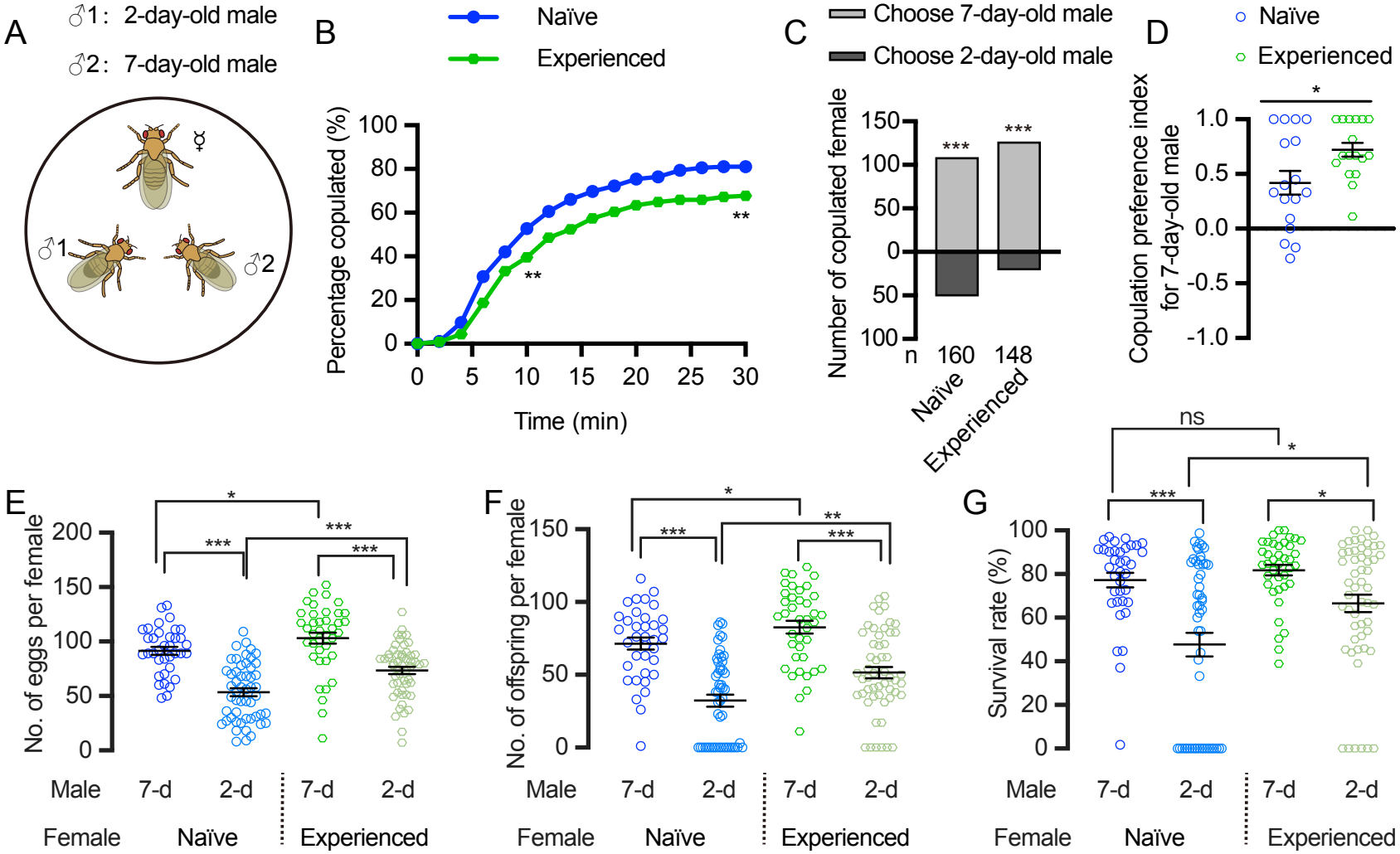
Futile courtship experience alters mate-choice outcomes and reproductive output. (*A*) Diagram of the binary-choice assay using one virgin female and two males (2-day-old and 7-day-old). (*B*) Cumulative copulation percentage for naïve versus experienced females paired with two males. n = 202 and 195 for naïve and experienced females, respectively. (*C*) Number of females copulating with the young (2-day-old) or mature (7-day-old) male. n = 160 and 148 for naïve and experienced females, respectively. Within each group, the proportion of females choosing the mature male was compared with a 1:1 expectation using a two-sided binomial test. ***p < 0.001. (*D*) Copulation preference index for the 7-day-old male in naïve versus experienced females. n = 17 for each. (*E-G*) Egg number (*E*), adult progeny number (*F*) and egg-to-adult survival rate (*G*) of naïve and experienced females after single-pair mating with a young (2-day-old) or mature (7-day-old) male. n = 39, 53, 36, and 52 from left to right. Chi-square test was performed in (*B*), comparing the 10-min and 30-min time points. Mann-Whitney U test was performed in (*D*). One-way ANOVA with Tukey’s post-hoc test for multiple comparisons was performed in (*E-G*). ns, not significant; *p < 0.05, **p < 0.01, and ***p < 0.001. Error bars represent SEM.

We next asked whether futile courtship experience also affects subsequent reproductive output. Because females in the choice assay predominantly mated with 7-day-old males, too few matings with 2-day-old males were available for a balanced comparison. We therefore measured reproductive output in single-pair matings, pairing each naïve or experienced female, all 7 days old at testing, with either a young (2-day-old) or a mature (7-day-old) male. We found that mating with a mature male increased egg number and offspring number in both experienced and naïve groups (Fig. 5E and 5F) and increased egg-to-adult survival (Fig. 5G). Prior female experience further affected reproductive output. Regardless of male age, experienced females laid more eggs, produced more progeny, and had a higher egg-to-adult survival rate than naïve females (Fig. 5E-5G). Together, these results show that experienced females mate less readily overall, show a stronger bias toward mature males among matings that occurred, and produce more offspring after mating.

## Discussion

Courtship that ends in mating has been studied extensively, but much less is known about how females respond to courtship that repeatedly fails to result in mating. Here, by separating courtship experience from copulation, we show that futile courtship progressively and reversibly reduces female receptivity. This experience requires wing contact and mechanosensory TMC neurons, and engages GABAergic earmuff neurons that can suppress pC1, a central node controlling female receptivity. Experienced females also show reduced pC1 responsiveness under weak activation and, among females that mate in a binary-choice assay, a stronger bias toward mature males. Together, these findings support a model in which repeated wing mechanosensory input engages a neural pathway involving TMC, earmuff, and pC1 neurons to produce a reversible change in female mating decisions (Fig. 6).

**Fig. 6.**
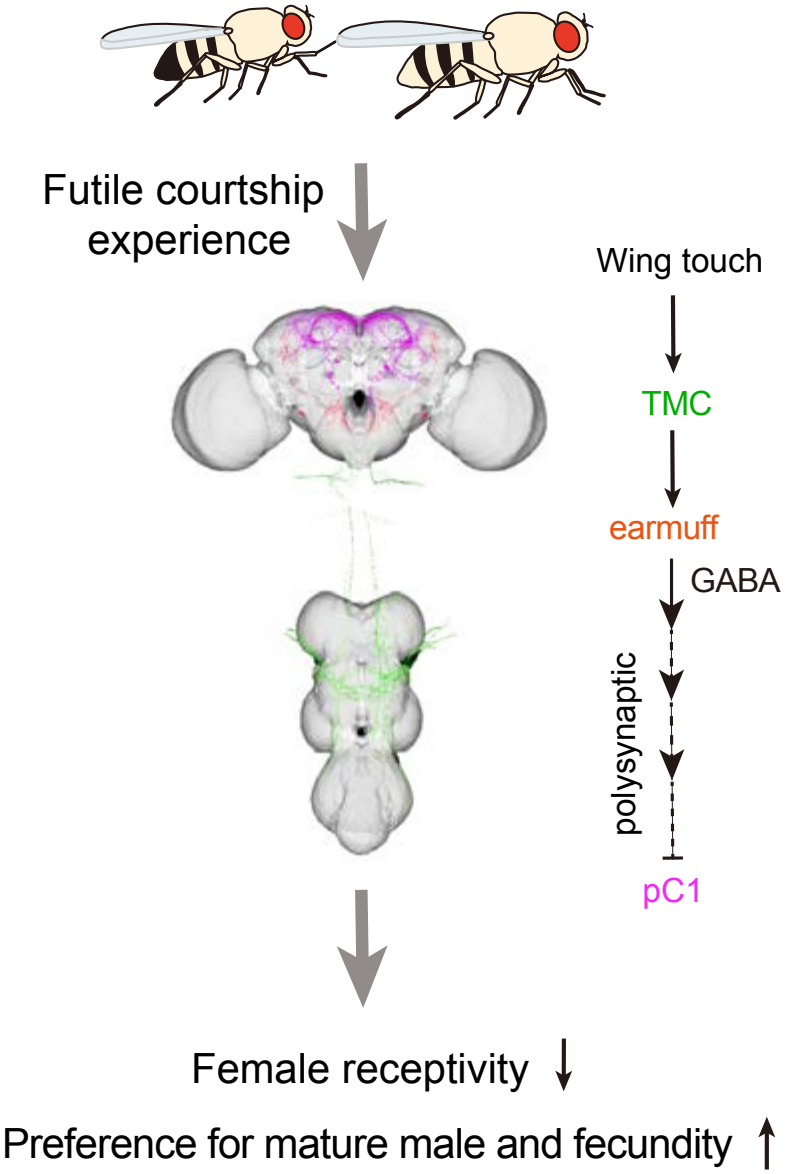
A model for how futile courtship experience recalibrates female mating decisions. Repeated courtship without copulation is detected through wing contact and TMC mechanosensory neurons. TMC input engages downstream GABAergic earmuff neurons, which functionally suppress pC1 neurons. Although experienced females are less receptive overall, they show a stronger bias toward mature males in a binary-choice assay and produce more offspring after mating.

Our results indicate that this experience depends mainly on mechanosensory input. Social experience can reshape behavior through distinct sensory pathways [53]. Mating experience increases female choosiness by reducing Or47b-dependent pheromone sensitivity [13], whereas the sensory experience of copulation itself engages mechanosensory Piezo neurons [12]. Social housing likewise modifies sensory and behavioral states in males, altering Or47b-dependent pheromone detection [54] and fighting strategies [55], and modulating locomotion through *ppk23* gustatory neurons [56]. By contrast, futile courtship experience did not require male-derived pheromonal or visual cues, whereas physical contact and the wing were required. Basal TMC activity in the mesothoracic neuromere was higher in experienced than in naïve females, and this difference was absent in wing-clipped females. TMC neurons have previously been implicated in food texture sensation, proprioception [38, 57, 58], and defensive behavior in mated females [59]. Whether the TMC population engaged by futile courtship overlaps functionally with these other functions remains to be determined.

A notable feature of this experience is its slow and reversible time course. The behavioral effect emerged only after several days of housing and declined within two days after males were removed, suggesting that courtship experience is accumulated over time. Consistent with this view, optogenetic activation of TMC or earmuff neurons reduced receptivity only when activation began before the receptivity assay. TMC activation was effective after 15 min of preactivation, whereas earmuff activation was effective after 5 min; however, because different drivers were used, these experiments do not establish distinct integration timescales for the two populations. Activation of either population confined to the assay was ineffective, indicating that acute activation alone is insufficient to reduce receptivity. Together, these temporal features are consistent with a mechanism that integrates repeated courtship input over time. A leaky-integrator model has been proposed to explain how social experience accumulates over time [60] and has also been applied to experience-dependent suppression of male aggression [61]. Whether a similar leaky-integration mechanism operates during futile courtship experience remains unknown.

Our data further suggest that futile courtship experience changes how readily pC1 is recruited. Female receptivity is strongly state dependent, with pC1 participating in several forms of state-dependent regulation. Diuretic hormone 44 signaling within pC1 promotes female receptivity [62], whereas mating suppresses receptivity through the SPSN-SAG pathway [18, 63], and Leucokinin signaling contributes to the unreceptive state of immature females [24]. Here, activation of earmuff neurons suppressed pC1 activity, consistent with the indirect connectivity suggested by the connectome. Experienced females also showed reduced pC1 responses under the weakest thermal activation while retaining responses to stronger activation. Thus, experienced females recruit pC1 less readily under weak activation, a pattern consistent with a higher activation threshold. Such a change in pC1 recruitment could make weaker courtship input less likely to elicit mating acceptance.

Exposure to the opposite sex without copulation has physiological consequences across taxa, including accelerated sexual maturation in female mice [64], altered metabolism in male mice [65], and shortened lifespan in male *Drosophila* [66-68] and in *C. elegans* hermaphrodites [69]. Our findings extend these observations by showing that prior courtship experience can also influence subsequent mate acceptance. This possibility fits a broader theoretical view in which mate acceptance is flexible rather than fixed, depending on factors such as the availability of potential mates and the costs of continued search. Accordingly, choosiness is predicted to increase when encounter rates are high and decrease as search costs rise [70, 71]. More generally, the reversibility of the futile-courtship effect is consistent with a flexible state that is updated by recent social experience, in line with broader evidence that social circuits are shaped by prior interactions [72].

Several questions remain about the interpretation and broader relevance of these findings. Our housing paradigm manipulates repeated courtship rather than encounter rate or search cost directly, so whether this plasticity functions as an adjustment to social conditions remains an open question. Experienced females showed a stronger bias toward mature males among females that mated, indicating a change in mate-choice outcome. Because experienced females also had a lower overall mating rate, whether this reflects a broader shift in underlying mate preference remains unresolved. Moreover, whether mature males provide stronger courtship and whether such differences lead to stronger pC1 activation also remain unknown. Finally, experienced females produced more offspring regardless of male age, but this effect was measured without mate choice, and its mechanism remains unresolved. Within these limits, our findings show that courtship need not culminate in mating to influence subsequent female mating behavior.

## Methods

### Fly stocks

Fly stocks and crosses were maintained on standard food medium at 22 °C or 25 °C and approximately 60% relative humidity under a 12 h light / 12 h dark cycle. *Canton-S* was used as the wild-type control. The following lines were obtained from the Bloomington *Drosophila* Stock Center: *ppk-GAL4* (BDSC_32078), *Poxn-GAL4* (BDSC_66685), *Orco-GAL4* (BDSC_26818), *UAS-shibire^ts^* (BDSC_66600), *UAS-RedStinger* (BDSC_8546), *UAS-CsChrimson.mVenus* (BDSC_55136), *UAS-GCaMP7s* (BDSC_79032), the earmuff split-GAL4 driver *R18B06-p65.AD attP40; VT050733-GAL4.DBD attP2* (BDSC_87346), and *pC1-SS2* (BDSC_86836) [18]. The following lines were gifts or were described previously: *UAS-mCD8GFP; fru^GAL4^* [73], *UAS-fruMi* [74], *fru^LexA^* [75], *fru^4-40^* [32], *TMC^GAL4^* [38], *piezo-GAL4*, *nan-GAL4* and *iav-GAL4* [76], and the restricted trans-Tango line *trans-Tango, QUAS-FLP; LexAop-FRT-RFP-Stop-FRT-ReaChR* [44]. RNAi lines against *GAD1* (TH02214.N) and *VGAT* (THU4304) were obtained from the Tsinghua Fly Center.

### Housing conditions

Virgin females were collected immediately after eclosion and reared for 7 d, unless otherwise stated, under one of two conditions. In the naïve condition, 20 virgin females were group-housed per vial. In the experienced condition, 10 virgin females were housed with 10 *fru*-RNAi or *fru* mutant males. *fru* mutant males were group-housed for 5 to 7 d before co-housing so that they had acquired experience-dependent courtship ability [32]. To control for the difference in female number between the two conditions, females were also housed at 20, 40 or 60 per vial and tested as described below (Fig. S1A).

### Female receptivity assay

Conditioned virgin females and 4- to 6-day-old wild-type *CS* males were loaded into separate layers of a two-layer round courtship chamber (10 mm diameter; 3 mm height per layer), with the two layers separated by a transparent plastic film. After a 30-minute recovery period, the film was removed to allow contact, and behavior was recorded for 30 minutes. The percentage of females copulating was recorded every 2 minutes to calculate the cumulative copulation percentage, and copulation latency was defined as the time from pairing to the initiation of copulation.

For the thermogenetic assay, virgin females expressing *UAS-shibire^ts^* under each sensory driver were collected after eclosion and housed with *fru*-RNAi males as described above. Each genotype was split into two housing conditions, one at the permissive temperature (22 °C) and the other at the restrictive temperature (30 °C), so that the neurons targeted by a given driver were silenced only in the 30 °C group and only during the 7-day housing period. After 7 days, females were transferred to 25 °C and allowed to acclimate for at least 30 min before receptivity was assayed against 4-6-day-old wild-type *CS* males at 25 °C. Flies carrying *UAS-shibire^ts^* without a *GAL4* driver were housed and tested in parallel at both temperatures to control for effects of housing temperature itself.

For optogenetic experiments, newly eclosed females expressing *CsChrimson* were reared for 7 days on food containing 1 mM all-trans-retinal in vials covered with aluminum foil to maintain darkness. These females were loaded into behavioral chambers in darkness, acclimated for 30 minutes, and receptivity was assessed as described above, except that recordings were performed under red LED light stimulation (620 nm, 0.92 µW/mm², Fastlaser Tech), using an infrared backlighting camera (HIK VISION). In all experiments except the optogenetic ones, fly food was placed at the bottom of the chambers for receptivity test.

### Male courtship index

Courtship intensity was quantified using the courtship index, defined as the percentage of time within a 10-minute observation period that a male performed any courtship behavior, analyzed using the LifeSongX software.

### Wing clipping

Within 1 day of eclosion, females were anaesthetized with CO₂ and both wings were cut close to the base with fine scissors, leaving the wing hinge intact. Flies were returned to their housing vials as soon as they recovered from anaesthesia, co-housed for 7 days as above, and then tested for receptivity against wild-type *CS* males.

### Wing-touch quantification

On the final day of the 7-day housing period, flies were taken directly from their housing vials and transferred to a two-layer courtship chamber (10 mm diameter). Each chamber contained one female and one *fru*-RNAi male from an experienced vial, or two females from a naïve vial. Behavior was video recorded for 10 min, and the number of times a foreleg of the other fly contacted a wing of the focal female was counted manually.

### Immunohistochemistry

Adult female flies were dissected in Schneider’s insect medium (Thermo Fisher Scientific) and fixed in 4% paraformaldehyde in PBS for 30 min at room temperature. Tissues were washed four times for 15 min each in PAT3 (0.5% Triton X-100 and 0.5% bovine serum albumin in PBS) and blocked at room temperature in PAT3 containing 3% normal goat serum (Jackson ImmunoResearch, Cat# 005-000-121, AB_2336990). Primary antibodies diluted in blocking solution were applied and tissues were incubated at 4 °C for approximately 24 h, washed four times for 15 min each in PAT3, incubated with secondary antibodies in blocking solution at 4 °C for approximately 24 h, washed again four times for 15 min each, and mounted in Vectashield (Vector Laboratories) for imaging.

Primary antibodies were mouse anti-Bruchpilot nc82 (Developmental Studies Hybridoma Bank, Cat# nc82, AB_2314866, 1:100), rabbit anti-GFP (Thermo Fisher Scientific, Cat# A-11122, AB_221569, 1:1000), mouse anti-GFP (Thermo Fisher Scientific, Cat# A-11120, AB_221568, 1:1000) and rabbit anti-RFP (Rockland, Cat# 600-401-379, AB_2209751, 1:500). Secondary antibodies were donkey anti-mouse Alexa Fluor 488 (Thermo Fisher Scientific, Cat# A-21202, AB_141607, 1:500), donkey anti-rabbit Alexa Fluor 488 (Cat# A-21206, AB_2535792, 1:500), donkey anti-mouse Alexa Fluor 555 (Cat# A-31570, AB_2536180, 1:500) and donkey anti-rabbit Alexa Fluor 555 (Cat# A-31572, AB_162543, 1:500). Alexa Fluor 647 phalloidin (Thermo Fisher Scientific, Cat# A22287, AB_2620155, 1:500) was applied together with the secondary antibodies.

### Ex vivo calcium imaging

To compare GCaMP fluorescence between naïve and experienced conditions, females expressing GCaMP7s in the neurons of interest, with wings either intact or clipped, were housed under the corresponding conditions and then dissected. Brains and ventral nerve cords were mounted in adult hemolymph-like saline (AHLS, pH 7.5; 2 mM CaCl₂, 5 mM KCl, 5 mM HEPES, 8.2 mM MgCl₂, 108 mM NaCl, 4 mM NaHCO₃, 1 mM NaH₂PO₄, 10 mM sucrose, 5 mM trehalose) and secured on a glass slide. GCaMP7s fluorescence was acquired as Z-stacks using identical imaging parameters across all samples. For each preparation, a maximum-intensity projection was generated from the same number of optical sections spanning the region of interest, and mean fluorescence intensity was quantified within a manually defined region of interest (ROI).

To measure calcium responses to ATP activation, female flies were dissected in AHLS and mounted on poly-L-lysine-coated coverslips submerged in 90 μL AHLS. Using a Zeiss LSM 710 confocal microscope, neuronal cell bodies within a defined brain region were imaged at 3 Hz. Following a 1-min baseline recording, 10 μL of 100 mM ATP solution was manually added with a micropipette to the imaging saline, achieving a final concentration of 10 mM to activate P2X₂-expressing neurons. Calcium responses were recorded for 5 min. All imaging data were analyzed in Fiji. Regions of interest (ROIs) were manually drawn around cell bodies. *ΔF/F*₀ was calculated as (*F* − *F*₀)/*F*₀, where *F* is the fluorescence intensity at each time point and *F*₀ is the average fluorescence during the baseline period. The peak response was quantified as the maximum Δ*F*/*F*₀ value observed after ATP application.

For temperature-shift calcium imaging assays, brains from ‘naïve’ and ‘experienced’ females were dissected in AHLS and transferred to a chamber filled with 10 μL AHLS, covered with a 22 × 22 mm glass coverslip. Temperature was controlled and monitored as previously described [49]. After recording GCaMP signals for 1 min at 22 °C to establish a baseline, the temperature was sequentially raised: to 27 °C in 6 s (held 54 s), then to 28.5 °C in 6 s (held 54 s), then to 30 °C in 6 s (held 54 s), then to 33 °C in 6 s (held 54 s), before returning to 22 °C in 6 s and holding for 114 s. All imaging data were analyzed in Fiji, with ROIs manually drawn around cell bodies. Δ*F*/*F*₀ was calculated as (*F* − *F*₀)/*F*₀, where *F*₀ is the average fluorescence during the initial 22 °C baseline. Peak Δ*F*/*F*₀ was quantified at each target temperature plateau.

### Mate choice assay

Each conditioned virgin female was placed with a 2-day-old and a 7-day-old *CS* male in a two-layer chamber (15 mm diameter). Males were reared in same-sex groups of ∼20 and distinguished by a white dot applied to the dorsal thorax with a marker pen. To control for any effect of marking, the 2-day-old male was marked in half of the trials and the 7-day-old male in the other half. Behavior was recorded for 30 min and the identity of the male achieving the first copulation was scored from video. The preference index was calculated per plate as (number of females mating with the 7-day-old male − number mating with the 2-day-old male) / total number of females that copulated. Females that did not copulate within 30 min were excluded from this calculation. Data are from 17 independent plates.

### Fecundity, offspring number and survival

After copulation, each female was transferred individually to a standard food vial and maintained at 25 °C. Females were transferred to fresh vials every 2 d over a 6-day egg-laying period, and the eggs laid in each vial were counted manually. Each vial was retained for 12 d after the female was transferred, by which time eclosion was complete, and the total number of eclosed adults was counted. Egg-to-adult survival rate was calculated for each female as the total number of eclosed adults divided by the total number of eggs laid over the 6-day period.

### Connectome analysis

Connectivity was analyzed in the FAFB-FlyWire adult brain dataset, version 783. Connections were considered only when supported by at least 8 synapses, and paths between earmuff and pC1 neurons were retrieved with a maximum of three hops.

### Statistics

Statistical analyses were performed in GraphPad Prism 9. The test used for each comparison is stated in the corresponding figure legend. Data are presented as mean ± SEM, and n refers to the number of individual flies unless stated otherwise.

Cumulative copulation percentages were compared between groups at the 10-min and 30-min time points using chi-square tests. Copulation latency and other continuous measures were first assessed for normality using the D’Agostino-Pearson test. Normally distributed data were compared using unpaired Student’s t-tests for two groups and one-way ANOVA followed by Tukey’s post-hoc test for more than two groups. Data that were not normally distributed were compared using Mann-Whitney tests for two groups and Kruskal-Wallis tests followed by Dunn’s post-hoc test for more than two groups. In the binary-choice assay the proportion of females copulating with the mature male (7 d) was compared with a 1:1 expectation using a two-sided binomial test, performed separately for naïve and experienced females (Fig. 5C); 95% confidence intervals for these proportions were calculated by the Wilson score method. The preference index was calculated per plate rather than per female, and the two groups were compared across 17 plates (Fig. 5D).

## Data availability

All data generated or analyzed during this study are included in the article and its supporting information files. Fly stocks and reagents used in this study are available from the corresponding author.

## Author contributions

J.C., S.W. and Y.P. designed research; J.C., P.Z. and L.Y. performed research; S.W. contributed new reagents and analytic tools; J.C., P.Z. and Q.P. analyzed data; and J.C. and Y.P. wrote the paper.

## Competing Interest Statement

No competing interest is declared.

## Acknowledgments

We thank the Bloomington *Drosophila* Stock Center and Tsinghua Fly Center for fly stocks. This work was supported by the National Natural Science Foundation of China (W2611027 and 32371067 to Y.P., 32200829 to J.C. and 32022011 to S.W.).

## Supplementary Figures

**Fig. S1.**
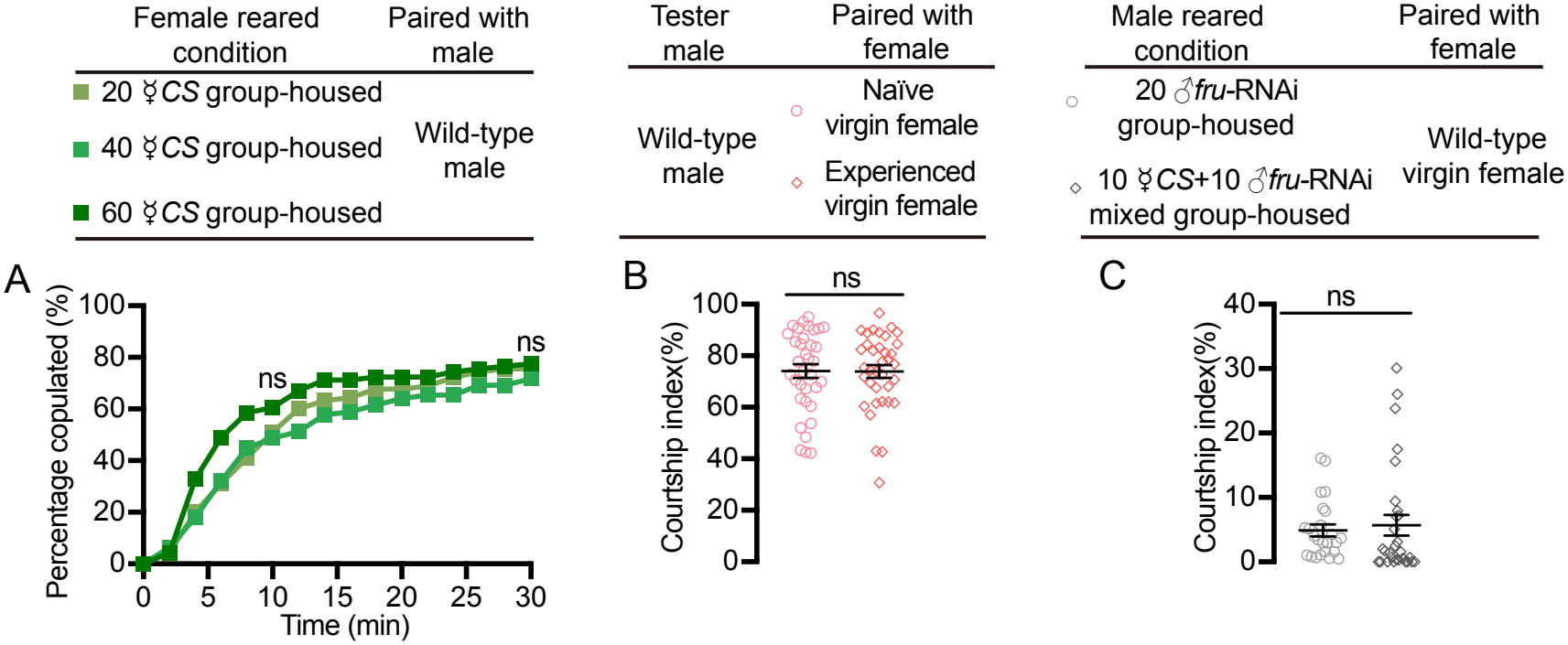
Control experiments for housing density and male courtship. (*A)* Cumulative copulation percentage of *CS* females single-sex-housed at 20, 40, or 60 females per vial for 7 days. n = 90, 78, and 94, respectively. (*B*) Courtship index of wild-type males paired with naïve virgin females (n = 35) or experienced virgin females (n = 36). (*C*) Courtship index of either single-sex-housed *fru*-RNAi males (n = 24) or mixed-housed *fru*-RNAi males with virgin females (n = 29), both tested against naïve virgin females. Copulation percentages at the 10- and 30-min time points were compared using chi-square tests in (*A*). Mann-Whitney U tests were used in (*B* and *C*). ns, not significant. Error bars represent SEM.

**Fig. S2.**
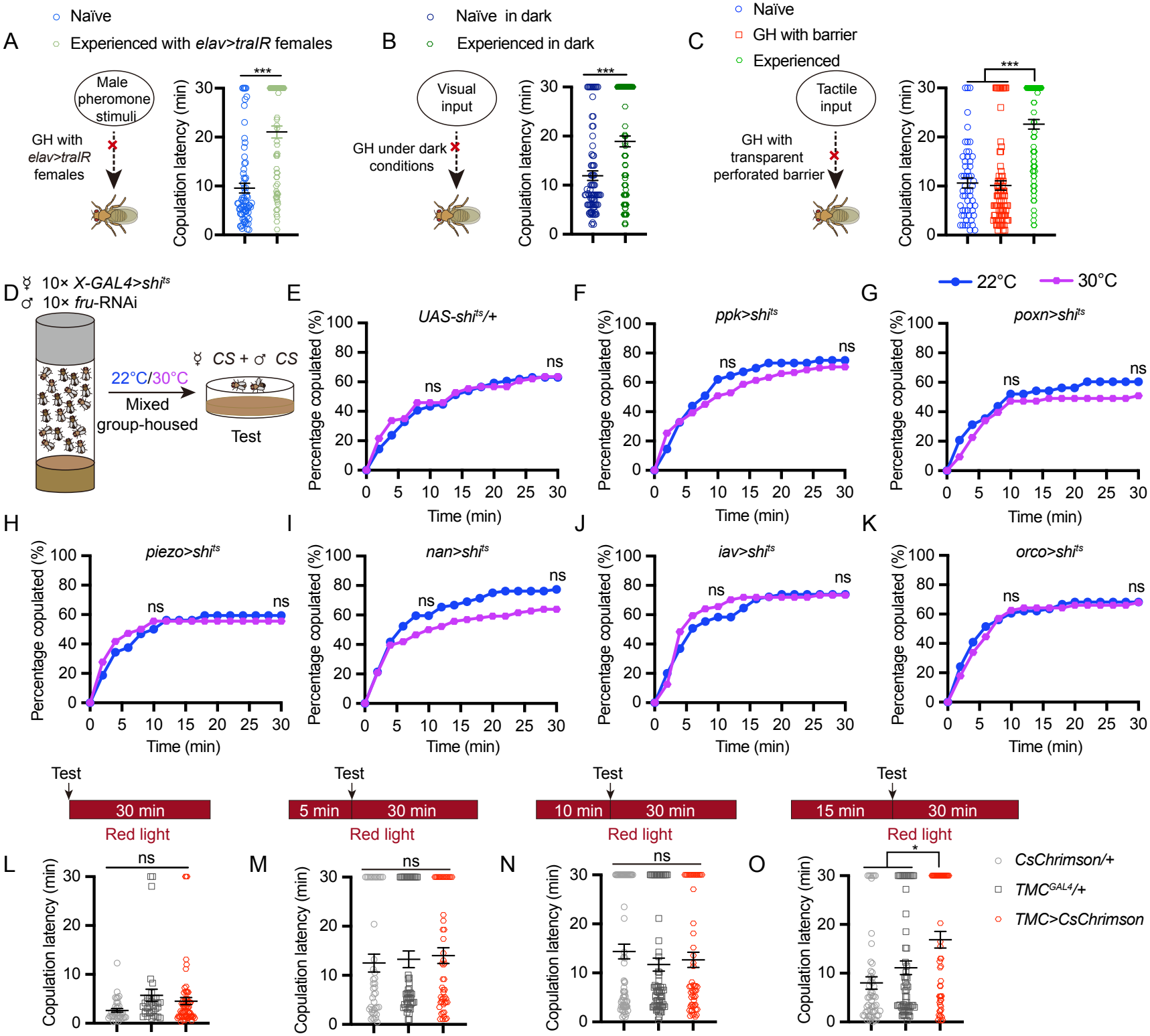
Mechanosensory input and TMC neurons contribute to the futile courtship effects. (*A*) Copulation latency of females group-housed with masculinized females for 7 days. n = 85 and 71 for naïve and experienced females, respectively. (*B*) Copulation latency of females group-housed with *fru-*RNAi males in constant darkness for 7 days. n = 83 and 100 for naïve in dark and experienced in dark, respectively. (*C*) Copulation latency of females housed separately from *fru-RNAi* males using a transparent perforated barrier. n = 54, 92, and 90. (*D*) Schematic diagram of screening sensory neurons mediating futile courtship effects. (*E-K*) Cumulative copulation percentage of females in which specific sensory neurons were temporarily silenced when group-housed with *fru-RNAi* males. n = 76, 74, 116, 153, 53, 48, 36, 32, 86, 84, 64, 65, 56, 66 from left to right. (*L-O*) Copulation latency following photoactivation of TMC neurons at defined behavioral phases. n = 36, 37, and 68 (*L*). n = 42, 49, and 50 (*M*). n = 68, 69, and 54 (*N*). n = 54, 61, and 54 (*O*). Copulation percentages at 10-min and 30-min time points were compared using Chi-square tests. Copulation latency data were analyzed with Mann-Whitney U tests or Kruskal-Wallis tests. ns, not significant. *p < 0.05, **p < 0.01, ***p < 0.001. Error bars represent SEM.

**Fig. S3.**
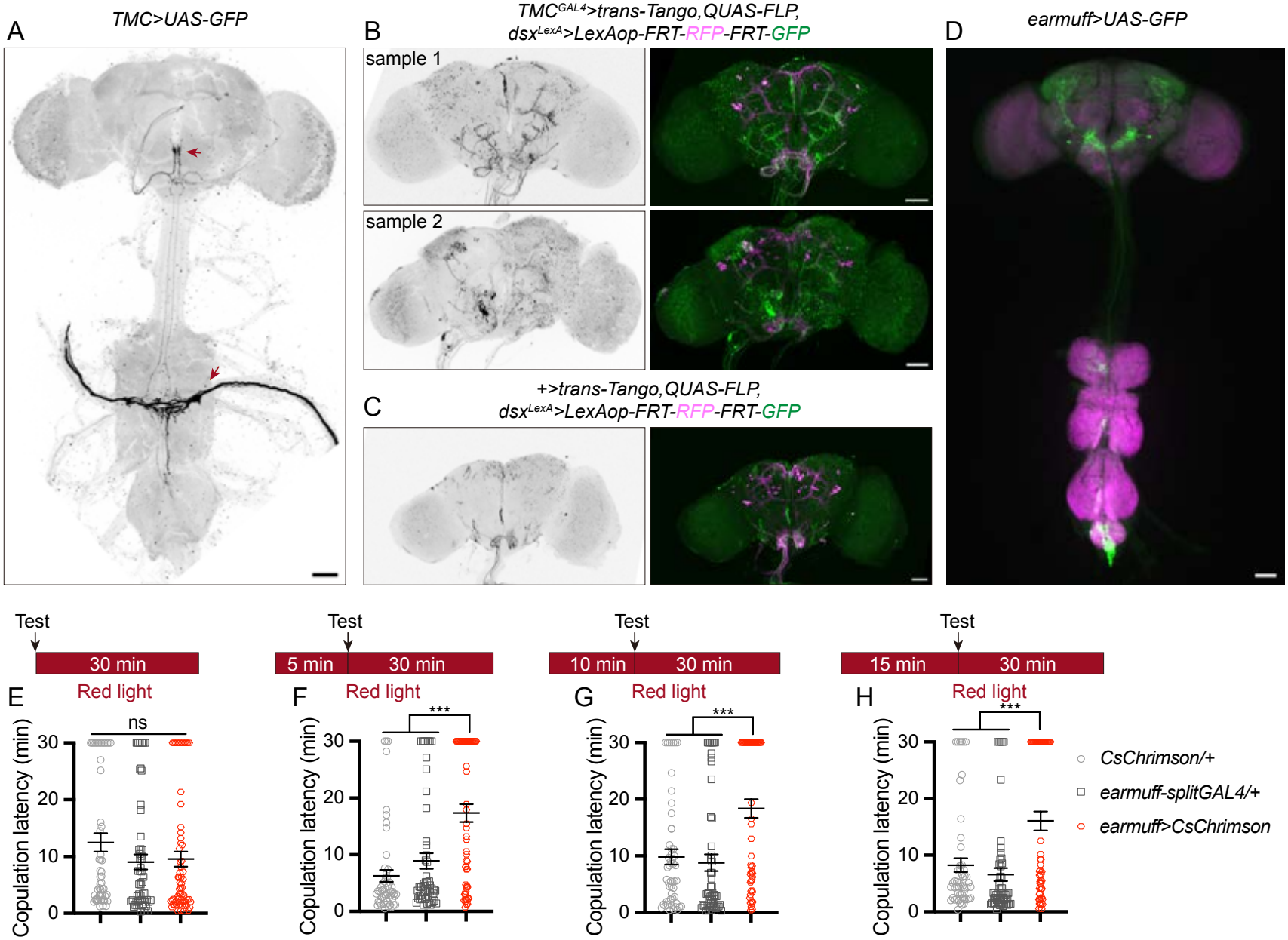
Characterization of TMC-*dsx* connectivity and earmuff neurons. (*A*) Expression pattern of *TMC* neurons in the central nervous system. Red arrows highlight the predominant expression in the VNC and weaker arborizations in the brain. Scale bars, 50 μm. (*B* and *C*) Synaptic connectivity between TMC and *dsx* neurons was examined using the restricted trans-Tango system, following the same approach used to identify TMC-to-*fru* connectivity in Fig. 3B. Experimental (*B*) and control (*C*) brains were stained with anti-GFP (green) and anti-RFP (magenta), respectively, to label TMC-downstream neurons and non-downstream neurons. Unlike the TMC-to-*fru* trans-Tango experiment, this approach did not detect a consistent pattern of GFP-labeled *dsx*-positive neurons downstream of TMC neurons. Scale bars, 50 μm. (*D*) Expression pattern of earmuff neurons in the central nervous system. (*E-H*) Copulation latency following photoactivation of earmuff neurons at defined behavioral phases. n = 62, 54, and 66 (*E*). n = 54, 53, and 60 (*F*). n = 53, 54, and 57 (*G*). n = 54, 54, and 60 (*H*). Copulation latency data were analyzed with one-way ANOVA. ns, not significant. *p < 0.05, **p < 0.01, ***p < 0.001. Error bars represent SEM.

**Fig. S4.**
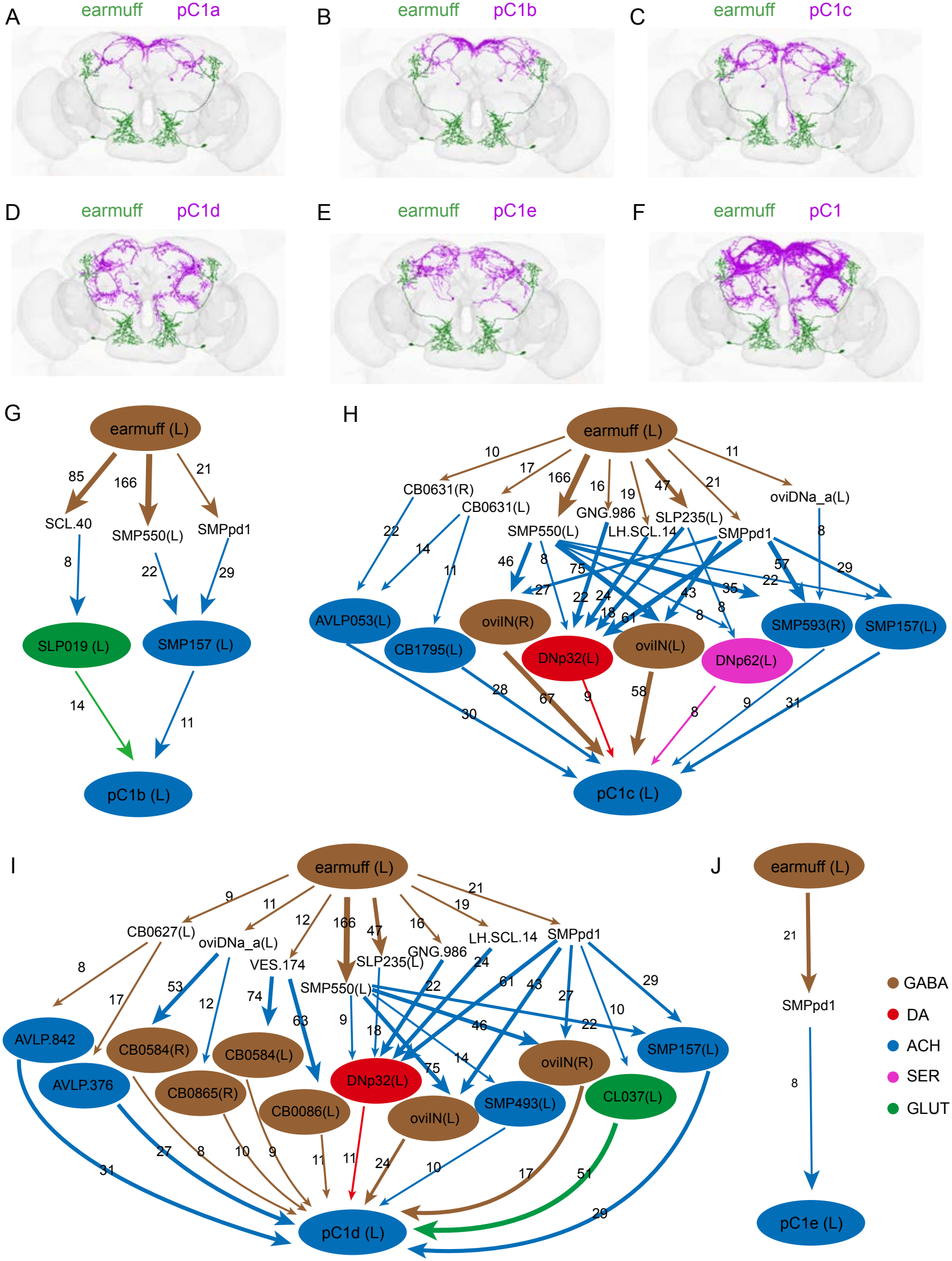
Morphology and multisynaptic pathways linking earmuff neurons to pC1 subtypes. (*A-E*) Electron microscopy reconstructions of earmuff neurons and distinct pC1 subtypes. (*F*) Electron microscopy reconstructions of earmuff neurons and pC1 neurons. (*G-J*) In addition to pC1a (shown in Fig. 4C), putative multisynaptic connectivity between earmuff neurons and pC1b-pC1e neurons was also identified using the FlyWire connectome dataset.

## Notes

### Competing Interest Statement

The authors have declared no competing interest.

